# Social conformity over strategic free-riding: Humans align their exploratory behaviour with that of others

**DOI:** 10.64898/2026.12.19.775212

**Authors:** Gota Morishita, Carsten Murawski, Huiwen (Jillian) Zha, Shinsuke Suzuki

**Author notes:** Corresponding authors: Gota Morishita,; Shinsuke Suzuki,.

## Abstract

1

Exploration–exploitation dilemma is one of the most challenging issues in human and machine decision-making: whether to acquire new information through costly exploration or to exploit existing knowledge. Yet how people adapt their exploratory behaviour to social contexts remains poorly understood. Strategic free-riding accounts predict that individuals would explore less when observing exploratory partners, benefiting from the information their partners acquire while avoiding the costs of exploring themselves. By contrast, social conformity accounts predict that individuals would explore more when their partners explore more, aligning their behaviour with that of their partners. Here, we tested these predictions in a preregistered experiment using a joint decision-making task. Model-agnostic and model-based analyses revealed that participants explored more with exploratory partners than with exploitative partners, supporting the social conformity account. These findings highlight social conformity, rather than strategic free-riding, as a key mechanism of how humans adapt their behaviour to the social environment.

**Author Summary:** Every day, we choose between sticking with familiar options and exploring unfamiliar ones to learn whether they might be better. For example, when deciding where to have dinner, we might return to a favourite restaurant or try a new one. Importantly, other people’s behaviour can influence this choice. If a friend often tries new restaurants, we might let them take the risk and learn from their experiences without exploring ourselves, a strategy known as free-riding. Alternatively, we might follow their lead and become more willing to try new places ourselves, reflecting social conformity. We investigated which of these competing accounts better explains people’s decisions. We found that people tended to explore more when their partners explored more, even though they could benefit from others’ discoveries without exploring themselves. This finding supports the social conformity account: people align their exploration with that of others even when strategic free-riding is possible. Our results suggest that seeing someone try unfamiliar options can change how willing we are to explore those options ourselves.

## 2 Introduction

Adaptive decision-making requires a balance between acquiring new information and using existing knowledge—a challenge known as the exploration–exploitation dilemma [1, 2, 3]. Decision-makers can explore unfamiliar options to acquire information about their potential value or exploit options already believed to yield relatively favourable outcomes. Exploration can improve future decisions by revealing the value of unfamiliar alternatives, but it can sacrifice immediate reward if those alternatives are less valuable than familiar options. Conversely, exploitation can maximise expected reward in the short term, but persistent exploitation may prevent decision-makers from discovering better alternatives. Effectively balancing these competing demands is therefore critical for successful decision-making over time [4].

This trade-off arises across many domains of everyday life [1, 2]. For example, when deciding where to eat, people choose between returning to a favourite restaurant for a relatively predictable, rewarding meal and trying a new restaurant that may reveal a better option but risks a disappointing meal. The same trade-off arises in higher-stakes decisions, such as when a company chooses between investing in an established technology and experimenting with an uncertain alternative. Theoretical computer scientists have developed a variety of algorithms to manage this trade-off [5]. Yet no single algorithm is optimal across the settings people encounter: an algorithm’s effectiveness depends on the environment, including its time horizon and uncertainty [6, 7, 8, 9]. Understanding how people adapt their exploratory behaviour across such environments is therefore important for explaining adaptive human behaviour.

Critically, social animals, including humans, rarely face the exploration–exploitation dilemma alone [2, 10]. Instead, they can address it collectively by sharing information that group members acquire through exploration. For example, honeybee foragers explore different nectar sources and communicate information about their quality to other members of the colony. This enables the colony to explore multiple sources in parallel and rapidly identify the most profitable source to exploit [2, 11]. Social information can therefore fundamentally alter the exploration–exploitation trade-off faced by an individual.

Within a group, the structure of the exploration–exploitation trade-off depends on how much others choose to explore or exploit. Some group members may explore widely and generate information about many alternatives; others may exploit familiar options and reveal little about unfamiliar ones. This raises a fundamental question: how should individuals adjust their exploratory behaviour in response to that of others? Economic theory predicts that observing others explore may reduce individuals’ need to explore for themselves [12, 13, 14]. Individuals can benefit from the information generated by others while avoiding the potential costs of their own exploration, a phenomenon known as *free-riding*. The strategic free-riding account therefore predicts that individuals should explore less when others explore more. By contrast, psychological accounts of *social conformity* suggest that humans are strongly influenced by others’ behaviour and often adjust their behaviour to align with those they observe [15, 16, 17]. This account predicts the opposite pattern: individuals would explore more when observing exploratory others and less when observing exploitative others. Social conformity may manifest through imitation [18, 19]. The social conformity account therefore predicts individuals would learn from others’ choices alongside rewards, showing greater imitation of exploitative than exploratory others.

Here, we tested these competing predictions in a preregistered joint decision-making experiment with partners who differed in the degree of random exploration. Specifically, we examined whether participants explored less or more when their partners explored more, as predicted by strategic free-riding and social conformity, respectively. Furthermore, social conformity could arise through imitation: individuals learn from others’ choices and adjust their own choices to match them as well as exploratory behavior [18, 19]. We therefore also examined whether participants’ tendency to imitate their partners’ choices varied with those partners’ exploratory behaviour.

## 3 Results

### 3.1 Experimental design and basic behaviour

Participants (*N* = 63) completed *six* sessions of a three-armed bandit task: *two* Individual and *four* Social sessions (Fig. 1AB). Session order was counterbalanced across participants (Fig. 1C). In each Individual session, participants repeatedly selected one of three options to obtain probabilistic rewards (Fig. 1A). The reward probabilities assigned to the three options remained fixed throughout each session. In each Social session, participants performed the task jointly with a partner (Fig. 1B). On each trial, participants chose an option and observed its reward outcome, followed by observing the partner’s choice and reward outcome. Crucially, participants interacted with a different partner in each of the four Social sessions (Fig. 1D): two partners were exploratory, exhibiting higher levels of random exploration, whereas the other two were exploitative, exhibiting lower levels. Partners’ choices were generated by a simple reinforcement-learning algorithm with the degree of random exploration manipulated through its *inverse-temperature* parameter (see Methods for details).

**Figure 1.**
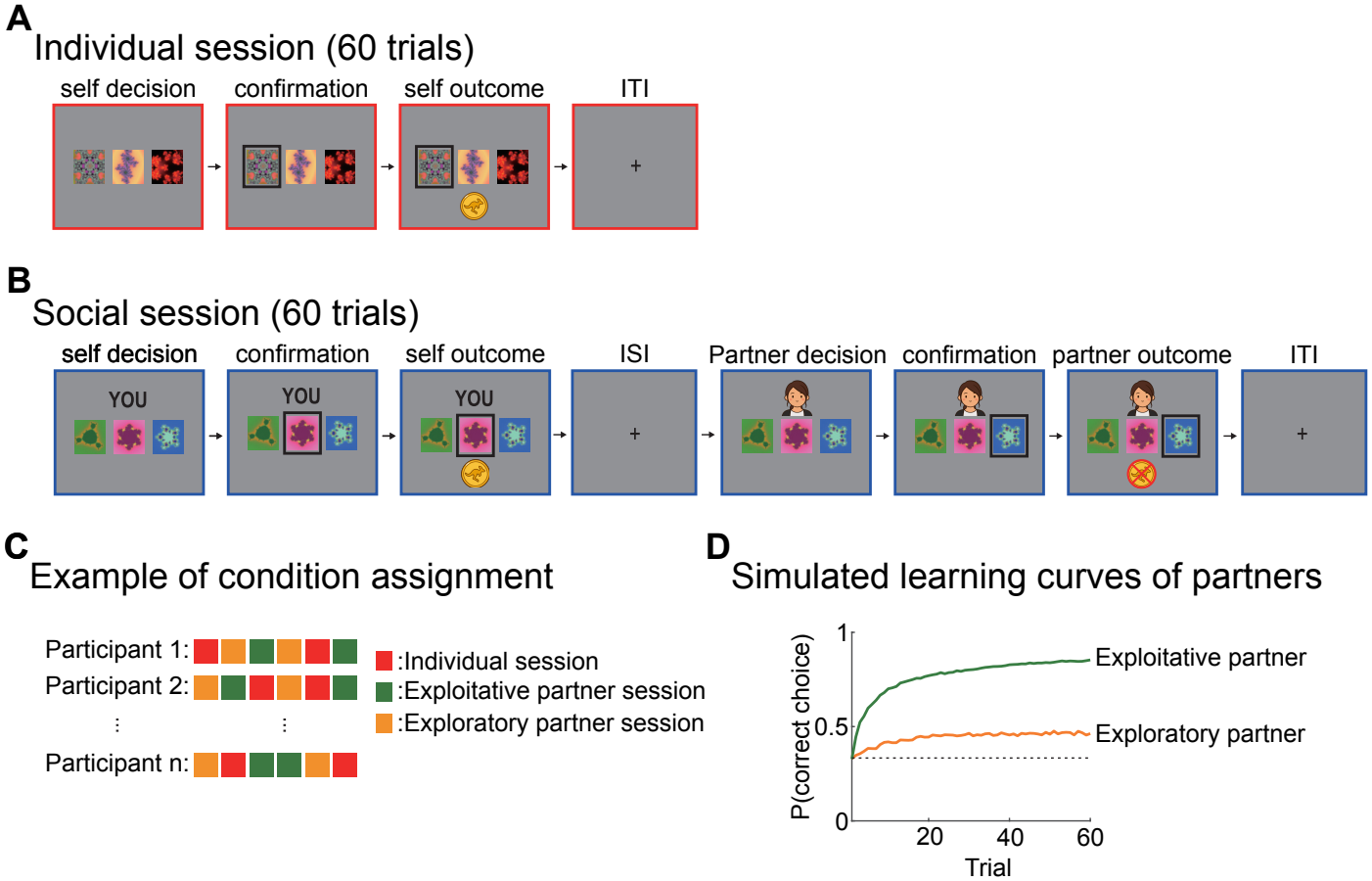
Experimental setting. **(A)** Timeline of an example trial in the *Individual* sessions. Participants chose among three options and observed the reward outcome. **(B)** Timeline of an example trial in the *Social* sessions. Participants first made their own choice and observed its reward outcome. Following an inter-stimulus interval (ISI), they observed their partner’s choice and its reward outcome. **(C)** Example order of the sessions. Each participant completed six sessions in a random order: two Individual sessions, two Social sessions with exploitative partners, and two Social sessions with exploratory partners. **(D)** Simulated learning curves for the exploitative and exploratory partners. The green and orange lines show the proportion of correct choices (i.e., selections of the option with the highest reward probability) in exploitative and exploratory partners, *respectively*. The dashed line indicates chance performance.

Before testing our main predictions, we confirmed that participants learned to identify the option with the highest reward probability through their own experience. In the Individual sessions, the proportion of correct choices (i.e., selections of the option with the highest reward probability) gradually increased over time and, overall, significantly exceeded chance (Fig. S1; 0.70 ± 0.02 [mean ± SEM across participants]; one-tailed *t*(62) = 20.03, *p <* .001).

Participants also benefited from the additional social information provided by their partners. Participants made the correct choices significantly more often in the Social than Individual sessions, both with exploratory partners (paired difference = 0.08 ± 0.02; one-tailed *t*(62) = 3.41, *p <* .001) and with exploitative partners (paired difference = 0.12 ± 0.02; one-tailed *t*(62) = 5.95, *p <* .001). However, the proportion of correct choices did not significantly differ between the Social sessions with exploratory and exploitative partners (*b* = −0.07 ± 0.08, *z* = −0.84, *p* = .399). Thus, observing a partner improved choice performance overall, but we found no reliable evidence that this performance improvement varied with the partner’s level of random exploration.

### 3.2 Evidence favouring social conformity over strategic free-riding in exploration

Strategic free-riding predicts that participants would decrease their own exploration as their partners become more exploratory, whereas social conformity predicts that they would increase it. To distinguish between the two competing accounts, we conducted two complementary analyses: one model-agnostic and one model-based.

In the model-agnostic analysis, we classified choices as *exploratory* when participants selected an option other than the current best option, defined as the one with the highest sample mean reward, and as *exploitative* otherwise. We then fitted a generalised linear mixed-effects model (GLMM) to examine the effect of partners’ exploratory behaviour on participants’ exploratory choices. This GLMM analysis provided weak but significant evidence for social conformity in exploration. Participants explored more frequently when paired with exploratory than with exploitative partners (Fig. 2A; *b* = 0.142±0.071, *z* = 1.99, *p* = .0465).

**Figure 2:**
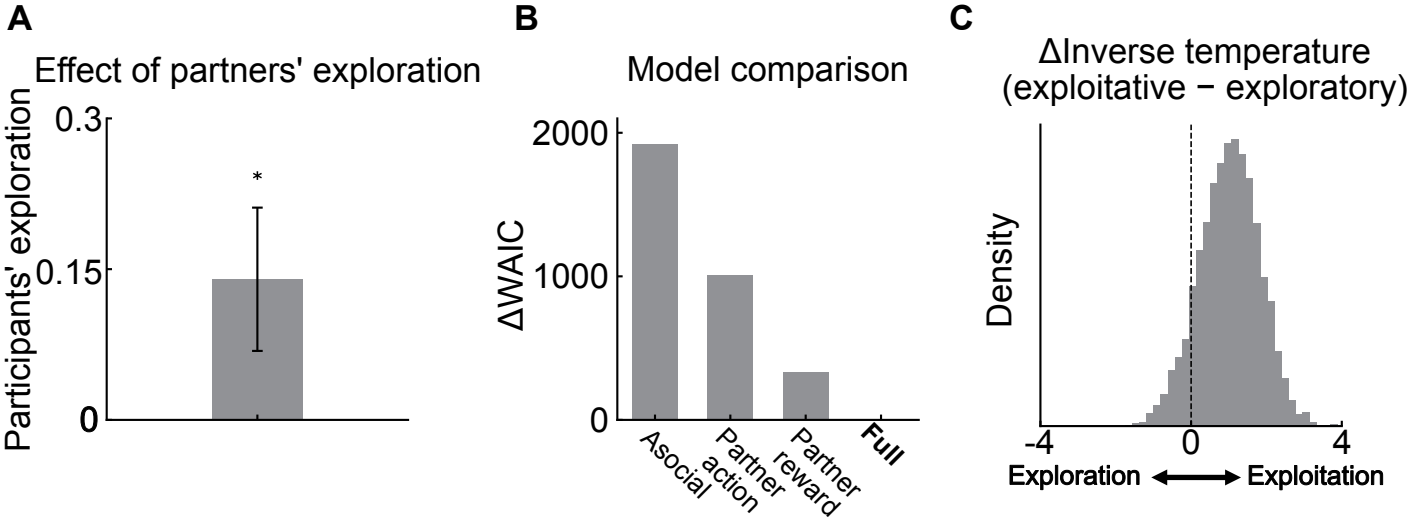
Model-agnostic and model-based analyses of participants’ exploratory behaviour. **(A)** Effect of partners’ exploration on participants’ exploration. The bar shows the effect of partner condition on participants’ exploratory choices, estimated from a generalised linear mixed-effects model (GLMM). The error bar indicates ±1 SE (\**p <* .05). **(B)** Model comparison. Bars show the difference in WAIC (ΔWAIC) between each candidate reduced model and the best-fit full model. Lower values indicate better model fit. The full model showed the best fit, as indicated by the bold label. **(C)** Difference in inverse temperature between partner conditions. The histogram shows the posterior distribution of the difference in inverse temperature between exploitative and exploratory partner conditions (exploitative − exploratory), estimated from the best-fit full model. Positive (negative) values indicate greater exploitation (exploration) when paired with exploitative than with exploratory partners. The dashed vertical line indicates zero (no difference between conditions).

We next employed computational modelling. Our full model assumes that participants estimate the value of each option by combining two types of learning: *reward-based* learning from their own and their partners’ past reward outcomes, and *imitation-based* learning from their partners’ past choices (see Methods for details). Participants then make a choice based on these combined option values, with the *inverse-temperature* parameter controlling choice stochasticity. This parameter serves as an index of random exploration, with lower values indicating greater random exploration [3]. We also constructed reduced models that learn option values from participants’ own rewards alone (*Asocial* model), from their own and their partners’ rewards (*Partner-reward* model), or from their own rewards and their partners’ choices (*Partner-action* model). Model comparison favoured the full model over the reduced models (Fig. 2B; see Table 1 for descriptions of all candidate models).

**Table 1:** Candidate computational models and parameters. Models were fitted to participants’ choices in Social sessions with exploratory and exploitative partners. All models learned from participants’ own reward outcomes; the second column lists the additional social information used. A check mark indicates that the parameter was estimated in the model, and a dash indicates that it was not included. The self-reward learning rate, *α*_self_, controlled updating from participants’ own reward outcomes; the partner-reward learning rate, *α*_other,outcome_, controlled updating from partners’ reward outcomes. The imitation learning rate, *α*_other,action_, controlled updating of choice tendencies from partners’ choices, independently of their reward outcomes. The imitation weight, *w*_imitation_, determined the relative contributions of imitation-based and reward-based learning to choice, with higher values indicating greater reliance on imitation-based learning. The inverse temperature, *β*, controlled choice stochasticity, with higher values indicating less random exploration. *k* denotes the number of psychological parameters per partner condition.

| Model | Social information used | *α*<sub>self</sub> | *α*<sub>other,outcome</sub> | *α*<sub>other,action</sub> | *w*<sub>imitation</sub> | *β* | *k* |
|---|---|---|---|---|---|---|---|
| Asocial | None | ✓ | – | – | – | ✓ | 2 |
| Partner-reward | Partner’s reward outcomes | ✓ | ✓ | – | – | ✓ | 3 |
| Partner-action | Partner’s choices | ✓ | – | ✓ | ✓ | ✓ | 4 |
| Full | Partner’s reward outcomes and choices | ✓ | ✓ | ✓ | ✓ | ✓ | 5 |

The model fitting procedure was validated through model and parameter recovery analyses using simulated data [20]. The generating models were generally recovered successfully, as indicated by the predominantly diagonal confusion matrix (Fig. S3A). Parameter recovery showed strong correspondence between generating and recovered values in both conditions (Fig. S3B,C).

The model-based analysis provided moderate evidence for social conformity in exploration, consistent with the model-agnostic findings. The estimated inverse-temperature parameter was lower when participants were paired with exploratory than with exploitative partners (Fig. 2C; difference [exploitative − exploratory]: Δ*β* = 1.01, 95% CrI [−0.59, 2.50], BF_+*−*_ = 8.62). These results together support the social conformity account: participants showed a higher level of random exploration with exploratory than with exploitative partners, contrary to the strategic free-riding prediction that people explore less when their partners explore more.

### 3.3 Evidence of social conformity through increased imitation

Social conformity in the present study can be expressed through imitation (i.e., learning from others’ choices). We therefore examined whether participants relied more strongly on imitation when paired with exploitative than with exploratory partners. As in the analysis of exploration, we used complementary model-agnostic and model-based approaches.

In the model-agnostic analysis, we fitted a generalised linear mixed-effects model (GLMM), which predicted each choice from three sources of information on the preceding trial: the partner’s choice, the partner’s reward outcome, and the participant’s own reward outcome (see Methods for details). This GLMM estimated the average effects of these information sources on participants’ choice behaviour across partner conditions (main effects; Fig. 3A) and differences in these effects between partner conditions (exploitative − exploratory; interaction effects with partner condition; Fig. 3B). The analysis showed that participants used both personal and social information to guide their choices, as indicated by significant main effects of the partner’s choice (Fig. 3A; *b* = 0.509 ± 0.026, *z* = 19.42, *p*_cor_ *<* .001), the partner’s reward outcome (*b* = 0.261 ± 0.026, *z* = 10.10, *p*_cor_ *<* .001), and the participant’s own reward outcome (*b* = 0.351 ± 0.034, *z* = 10.19, *p*_cor_ *<* .001).

**Figure 3:**
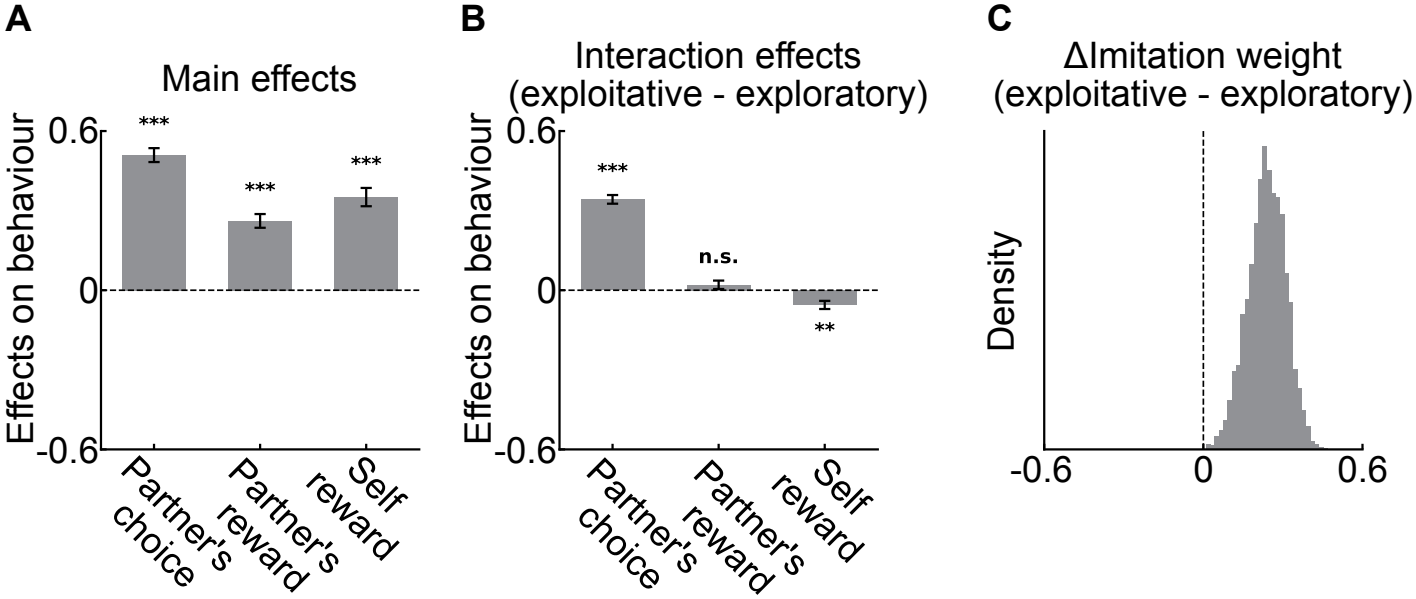
Model-agnostic and model-based analyses of participants’ choice behaviour. **(A)** Main effects. Bars show the effects of partners’ choices, partners’ rewards, and participants’ own rewards on participants’ choices, estimated from a generalised linear mixed-effects model (GLMM). Error bars indicate ±1 SE (\*\*\**p <* .001). **(B)** Interaction effects. Bars show the interactions between partner condition (exploitative − exploratory) and partners’ choices, partners’ rewards, and participants’ own rewards, estimated from the same GLMM as in (A). Positive values indicate larger effects when paired with exploitative than with exploratory partners. Error bars indicate ±1 SE (\*\**p <* .01, \*\*\**p <* .001; n.s., not significant). **(C)** Difference in imitation weight between partner conditions. The histogram shows the posterior distribution of the difference in imitation weight between exploitative and exploratory partner conditions (exploitative − exploratory), estimated from the best-fit model. Positive values indicate greater reliance on imitation-based learning when paired with exploitative than with exploratory partners. The dashed vertical line indicates zero (no difference between conditions).

Crucially, participants imitated exploitative partners more strongly than exploratory partners. Specifically, the effect of partners’ choices on participants’ choice behaviour was greater when paired with exploitative than with exploratory partners, as indicated by a significant interaction between partners’ choices and partner condition (Fig. 3B, *b* = 0.343 ± 0.016, *z* = 20.94, *p*_cor_ *<* .001). In a preregistered robustness check, we controlled for participants’ preceding choices to test whether choice perseveration could account for their stronger imitation of exploitative partners. The effect of the partner’s choice remained stronger with exploitative than with exploratory partners, as indicated by a significant interaction between partners’ choice and partner condition (Fig. S2; *b* = 0.197 ± 0.019, *z* = 10.25, *p*_cor_ *<* .001). Thus, participants’ tendency to repeat their own choices did not fully account for their stronger imitation of exploitative partners. The effect of the partner’s reward outcomes was similar with exploitative partners and exploratory partners, with no significant interaction between partners’ reward outcome and partner condition (Fig. 3B, *b* = 0.020 ± 0.016, *z* = 1.29, *p*_cor_ = 1.0). In contrast, the effect of participants’ own reward outcomes was stronger with exploratory partners than with exploitative partners, as indicated by a significant interaction between participants’ own reward outcome and partner condition (Fig. 3B, *b* = −0.055 ± 0.015, *z* = −3.60, *p*_cor_ = .002).

The model-based analysis provided converging evidence for stronger imitation of exploitative partners. In our best-fit full model (see Section 3.2 and Methods for details), participants were assumed to compute the value of each option by combining reward-based and imitation-based learning, with a weight parameter governing their relative contributions. The estimated imitation weight (i.e., weight assigned to imitation-based learning) was higher with exploitative than with exploratory partners (Fig. 3C; difference [exploitative − exploratory]: Δ*w*_imitation_ = 0.24, 95% CrI [0.09, 0.37], BF_+*−*_ *>* 1000; see Fig. S4 for posterior distributions of differences in the remaining three parameters between partner conditions and Fig. S5 for condition-specific posterior distributions of all five parameters). Together, those model-agnostic and model-based analyses demonstrated that participants relied more strongly on imitation when paired with exploitative partners, suggesting greater social conformity towards exploitative than towards exploratory partners.

## 4 Discussion

The present study investigated whether and how people adjust their exploratory behaviour in response to that of others. Theoretical work in economics predicts that individuals would explore less when others explore more, because they can benefit from information generated by others while avoiding the costs of their own exploration (i.e., strategic free-riding) [13, 14]. By contrast, the social conformity account in psychology [15, 16, 17] makes the opposite prediction: individuals would explore more when others explore more, aligning their behaviour with that of their social partners. In a preregistered joint decision-making experiment, we found that participants tended to explore more when paired with exploratory than with exploitative partners, supporting the social conformity account. Furthermore, participants relied more strongly on imitation when paired with exploitative partners. Together, these findings highlight the role of social conformity in how people adapt their exploratory behaviour to social environments.

Our finding is consistent with a broader literature showing that humans often imitate others even when copying provides no clear instrumental advantage [21, 22]. The tendency to imitate others emerges early in development [23, 24, 25]. Research on overimitation provides a particularly striking example: children reproduce even causally irrelevant demonstrated actions [22] and do so more readily than chimpanzees or bonobos in comparable tasks [26, 27]. Our findings suggest that this propensity to conform extends to exploration: people may match others’ exploratory behavior even when they could instead rely on the information others generate.

Few social-learning studies to date have examined how people adjust their exploratory behaviour in response to that of others [28]. Previous studies addressing related questions have focused on differences in exploratory behaviour with and without social information. For instance, Toyokawa et al. [12] found that participants made fewer exploratory choices when they could observe other group members’ previous choices than when they learned individually. Witt et al. [29] similarly provided model-based evidence that social information partially replaced directed exploration. These studies, however, did not examine whether people adjust their exploration according to how much others explore.

Danwitz and von Helversen [30] found that participants explored more when observing more exploratory partners, consistent with the social conformity account. However, their experimental design did not allow a direct test of the strategic free-riding account. Participants could observe their partners’ choices but not their reward outcomes, preventing them from directly using the reward information generated by their partners’ exploration. In our task, by contrast, participants observed both their partners’ choices and reward outcomes. This gave them the opportunity to benefit from information acquired by their partners while reducing the costs of their own exploration (i.e., strategic free-riding).

Social conformity could arise through imitation: individuals learn from others’ choices to imitate observed choices [18, 19]. We used regression analysis and computational modelling to test whether participants imitated partners differently depending on how much those partners explored. Both analyses provided converging evidence that participants imitated exploitative partners more strongly than exploratory partners. This finding is consistent with two previous findings: people rely more strongly on predictable (less exploratory) partners’ actions [31], and a preference for low-noise (exploitative) partners is associated with greater reliance on imitation [19].

A central limitation of this study is that our manipulation of partner random exploration also affected other partner characteristics, particularly their success and predictability. Exploratory partners were less successful and less predictable, whereas exploitative partners were more successful and more predictable. Greater random exploration increased the likelihood of selecting options with lower expected rewards, thereby reducing overall performance. At the same time, the increased randomness in exploratory partners’ choices made their behaviour less consistent and more difficult to predict. Conversely, exploitative partners selected higher-value options more consistently, resulting in greater success and more predictable behaviour. The stronger social conformity towards exploitative partners therefore cannot be attributed solely to their lower level of random exploration. Participants may also have been influenced by their greater success [32, 33, 34], greater predictability, or a combination of these characteristics. This ambiguity reflects a broader challenge in social-learning research, because variation in exploration often co-occurs with differences in the information, performance, and behavioural consistency that observers experience [28]. Although experimentally challenging, future studies could attempt to disentangle these factors, for example by matching partners on performance while varying their level of random exploration, or by independently manipulating cues to partner reliability.

A second limitation is that we manipulated random exploration but not directed exploration, which are distinct components of human exploratory behaviour [6]. We focused on random exploration because it can persist throughout a session, whereas directed exploration may diminish as uncertainty about the options is resolved [3]. Manipulating random exploration therefore allowed us to maintain a stable difference in partners’ exploration. Future studies should therefore examine effects of others’ directed exploration on participants’ exploratory behaviour. Such work could clarify whether social conformity and strategic free-riding differ depending on whether others’ exploration appears random or directed.

An important direction for future research is to extend this question from small groups to larger groups. Our task involved observing one partner at a time, whereas real-world social learning often involves information generated by multiple people. In larger groups, individuals could reduce their own exploration when others collectively gather sufficient information, selectively imitate particular group members, or follow the behaviour of the majority [12, 35, 36, 37]. These processes may interact in ways that cannot arise in small-group settings. Studying how people balance their own exploration with information generated by multiple others may therefore provide a fuller account of how exploratory behaviour and social learning are coordinated at the group level.

In sum, the present study shows that social conformity, rather than strategic free-riding, shapes how people adapt their exploratory behaviour to that of others. Participants tended to explore more when their partners explored more, even though observing their partners’ reward outcomes provided an opportunity to benefit from others’ exploration while reducing their own. Our findings suggest that, in social contexts, conformity can outweigh strategic free-riding in shaping exploratory behaviour.

## 5 Methods

### 5.1 Ethics and preregistration

The study was approved by the University of Melbourne Human Research Ethics Committee (Ethics ID 24578). All participants provided written informed consent. Participants were told that their simulated partners were other participants; they were debriefed after the experiment and given a further opportunity to withdraw their data.

The hypotheses, experimental design, behavioural analyses, and computational modelling analyses were preregistered after a pilot experiment and before collection of the main-experiment data (https://osf.io/t6b4n).

### 5.2 Participants

Participants aged 18–35 years were recruited through the University of Melbourne student portal. The analysed main-experiment sample comprised 63 participants (40 female and 23 male; age range, 18–31 years; mean ± SD, 23.14± 3.07 years). Participants received an A$10 show-up payment and performance-dependent compensation. Before the task, they read illustrated instructions and completed a comprehension quiz.

### 5.3 Experimental design and procedure

Participants completed a three-armed bandit task in which they chose among fractal images to obtain probabilistic rewards (Fig. 1). The task comprised six sessions of 60 trials: two Individual sessions, in which participants learned from their own choices and reward outcomes, and four Social sessions, in which they also observed a partner’s choices and reward outcomes. A different partner appeared in each Social session; two were exploratory and two were exploitative. Session order was counterbalanced across participants.

The three options had reward probabilities of 0.25, 0.50, and 0.75. Stimulus identities, screen positions, and reward assignments remained fixed within each session and were randomised between sessions and participants. Participants were informed that reward probabilities would remain stable within a session but were not told the number of trials. In Social sessions, participants and partners faced the same stimulus–reward mapping.

Each trial began with the participant’s choice and reward outcome. In Social sessions, this was followed by the partner’s choice and reward outcome, so social information was available for the participant’s subsequent decision. A face identified the partner, using images from a standardised face database [38]. The face and coin images in Fig. 1 were generated using ChatGPT (OpenAI) for illustrative purposes only and were not presented to participants. Participants were told that they were observing another participant’s behaviour in real time. Partners were reinforcement-learning agents that updated option values from both their own and the participant’s reward outcomes, using a learning rate of *α* = 0.3.

Partners’ random exploration was manipulated through the inverse temperature of a softmax choice rule: exploratory partners had *β* = 1.5, and exploitative partners had *β* = 20. Lower inverse temperature produced less consistent selection of the currently highest-valued option, corresponding to greater random exploration.

### 5.4 Behavioural analyses

Comparisons between partner conditions included only Social sessions. Partner condition was effect coded as +1 for exploratory and −1 for exploitative partners. Generalised linear mixed-effects models (GLMMs) used a binomial distribution and logit link, with two-sided Wald tests for fixed effects.

#### Learning and performance

Performance was defined as the proportion of choices of the option with the highest reward probability, averaged across the two sessions in each condition. One-tailed one-sample *t*-tests assessed performance relative to chance (1*/*3), and one-tailed paired *t*-tests compared each Social condition with the Individual condition; the comparisons in Fig. S1 use two-sided tests. A trial-level GLMM compared correct-choice probability between partner conditions, with participant-specific intercepts and slopes for condition.

#### Exploration

Following previous work [12], exploration was defined relative to the sample mean reward for each option. Means combined the participant’s and partner’s reward outcomes observed before the current decision within that session; unobserved options were assigned a value of zero. Choices of an option with the highest sample mean, including ties, were classified as exploitative, and all other choices as exploratory. The first trial of each session was excluded. A GLMM predicted the probability of an exploratory choice from partner condition, with participant-specific intercepts and slopes.

#### Effects of choices and reward outcomes

We examined how personal and social information influenced subsequent choice using separate GLMMs for the three options, distinguished by their reward probabilities. Each model predicted choice of the target option from the participant’s reward outcome, the partner’s reward outcome, and the partner’s choice on the preceding trial, together with partner condition and its interactions with these three predictors. Models included participant-specific intercepts and slopes for the three information predictors.

The partner-choice predictor was coded +1 for selection of the target option and −1 otherwise. Predictors for reward outcomes were coded +1 for rewarded choices of the target option, −1 for unrewarded choices, and 0 for choices of another option. Predictors were standardised, and only successive trials within the same session were included. Coefficients were pooled across options by inverse-variance weighting. Bonferroni correction covered the six tests of the three information effects and their interactions with condition. A preregistered control analysis additionally included the participant’s preceding choice, coded as for partner choice, its interaction with condition, and a participant-specific slope to account for choice perseveration.

### 5.5 Computational models

Four reinforcement-learning models were fitted to choices in Social sessions to distinguish learning from personal reward outcomes, learning from observed reward outcomes, and imitation-based learning (Table 1). All models learned from participants’ own reward outcomes. The *Asocial* model used only this information. The *Partner-reward* model additionally learned from the partner’s reward outcomes, whereas the *Partner-action* model additionally used imitation-based learning from the partner’s choices. The *Full* model combined all three sources of information as follows.

#### Reward-based learning

The expected reward for option *a*, denoted *Q*_*a*_, was initialised to 0.5 in each session. After the participant chose *c*_*t*_ and received reward outcome *r*_*t*_ on trial *t*, its value was updated by a reward prediction error, scaled by the *self-reward learning rate, α*_self_ [39]:

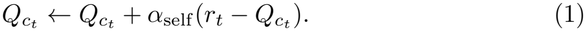

After observing the partner choose *d*_*t*_ and receive reward outcome *o*_*t*_, the corresponding value was updated using the *partner-reward learning rate, α*_other,outcome_ [40]:

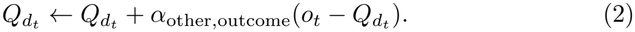

Reward outcomes were coded as 1 for reward and 0 otherwise. Updates followed the presentation order of personal and partner reward outcomes; values of options for which no reward outcome was observed remained unchanged.

#### Imitation-based learning

The model learned a separate tendency to choose each option from the partner’s actions, independently of their reward outcomes [19]. These tendencies, *T*_*a*_, were initialised to 1*/*3 in each session and updated according to

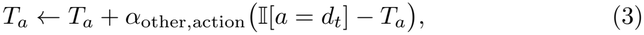

where *α*_other,action_ is the *imitation learning rate*, and I[*a* = *d*_*t*_] equals 1 for the partner’s chosen option and 0 otherwise. Thus, observing an action increased its tendency towards 1 while reducing the tendencies of unchosen actions towards 0.

#### Choice rule

Reward-based values and imitation tendencies were combined to guide choice:

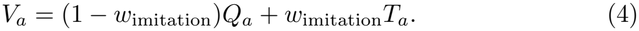

The *imitation weight, w*_imitation_ ∈ [0, 1], governed the relative contribution of imitation-based learning. Choice probabilities followed a softmax rule,

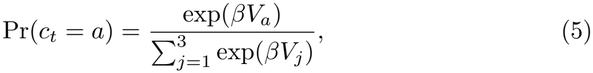

where *β >* 0 is the *inverse temperature*, with higher values indicating less random exploration. Models without imitation-based learning used reward-based values alone in this choice rule.

### 5.6 Model fitting and comparison

Models were estimated hierarchically in Stan [41], with participant-level parameters for the exploratory-partner condition and an exploitative-minus-exploratory difference drawn from population-level normal distributions. Parameters were shared across sessions with the same partner type, while learned values were reset between sessions. Learning rates and imitation weights were transformed to (0, 1) with the logistic function, and inverse temperature was transformed using *β* = log(1 + exp(*z*)) [42].

On the unconstrained scale, population means had *N* (0, 2) priors for the baseline and *N* (0, 1) priors for the condition difference, with the second argument denoting the standard deviation. Population standard deviations had half-normal *N* ^+^(0, 1) priors. These replaced the preregistered half-Cauchy(0, 3) priors, and the softplus transformation for inverse temperature replaced an exponential transformation, because the preregistered specification produced convergence problems. Four chains each comprised 1,000 warm-up and 1,000 retained iterations. Convergence was assessed using rank-normalised 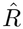 [43]. Models were compared using the widely applicable information criterion (WAIC) [44].

Population parameters were summarised by transforming the population means to their natural scales and reporting posterior means and 95% credible intervals. Condition differences were defined as exploitative minus exploratory. Directional evidence was quantified by BF_+*−*_ = Pr(Δ *>* 0 | *y*)*/* Pr(Δ *<* 0 | *y*), given equal prior probabilities for the two directions [45]. Learning-rate contrasts in Fig. S4 were summarised on the natural learning-rate scale.

### 5.7 Model and parameter recovery

Recovery analyses assessed model identifiability and parameter estimation under the experimental design [20]. For model recovery, 30 complete parameter sets were drawn from each model’s fitted posterior to generate 120 datasets. All four candidates were fitted to each dataset, and the correspondence between generating models and models selected by WAIC was summarised in a confusion matrix.

For parameter recovery, 30 sets of population parameters were uniformly generated 0.05–0.95 for learning rates and imitation weights and 0.5–20 for inverse temperature. Each simulated dataset reproduced the main experiment’s sample size, Social sessions, and partner algorithms. The full model was refitted, and generating parameters and condition differences were compared with their posterior estimates.

## AI disclosure

ChatGPT Astra (OpenAI) was used to assist with manuscript wording and editing, code development, and data analyses.

## Data availability

The behavioural data and analysis codes supporting the findings of this study are deposited on Zenodo at https://doi.org/10.5281/zenodo.23685997. Access to the deposited files is currently restricted.

## Author contributions

G.M., S.S. and H.J.Z. conceived and designed the study. G.M. and S.S. developed the experimental task and computational models. G.M. collected and analysed the data and wrote the first draft of the manuscript. G.M., S.S. and C.M. reviewed and revised the manuscript. S.S. and C.M. supervised the study.

## Supplementary Figures

**Figure S1:**
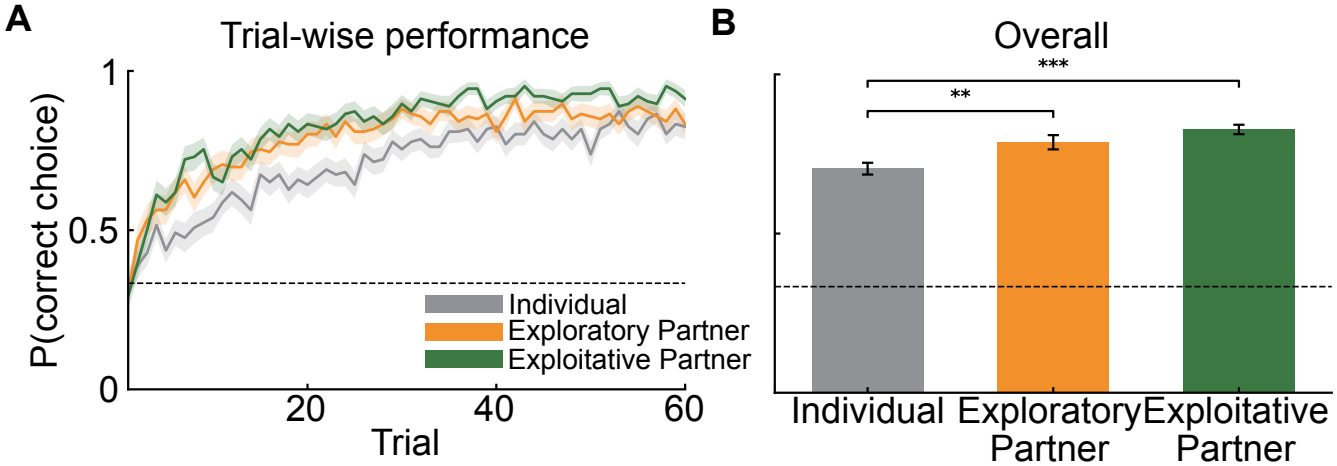
Task performance. **(A)** Trial-wise performance. Lines show the proportion of correct choices (i.e., selections of the option with the highest reward probability) across trials in the individual (grey), exploratory partner (orange), and exploitative partner (green) conditions. Shaded regions indicate ±1 SE. **(B)** Overall performance. Bars show the average proportion of correct choices in each condition. Error bars indicate ±1 SE. Asterisks indicate significant differences between conditions (\*\**p <* .01, \*\*\**p <* .001). In both panels, dashed horizontal lines indicate chance-level performance (1*/*3).

**Figure S2:**
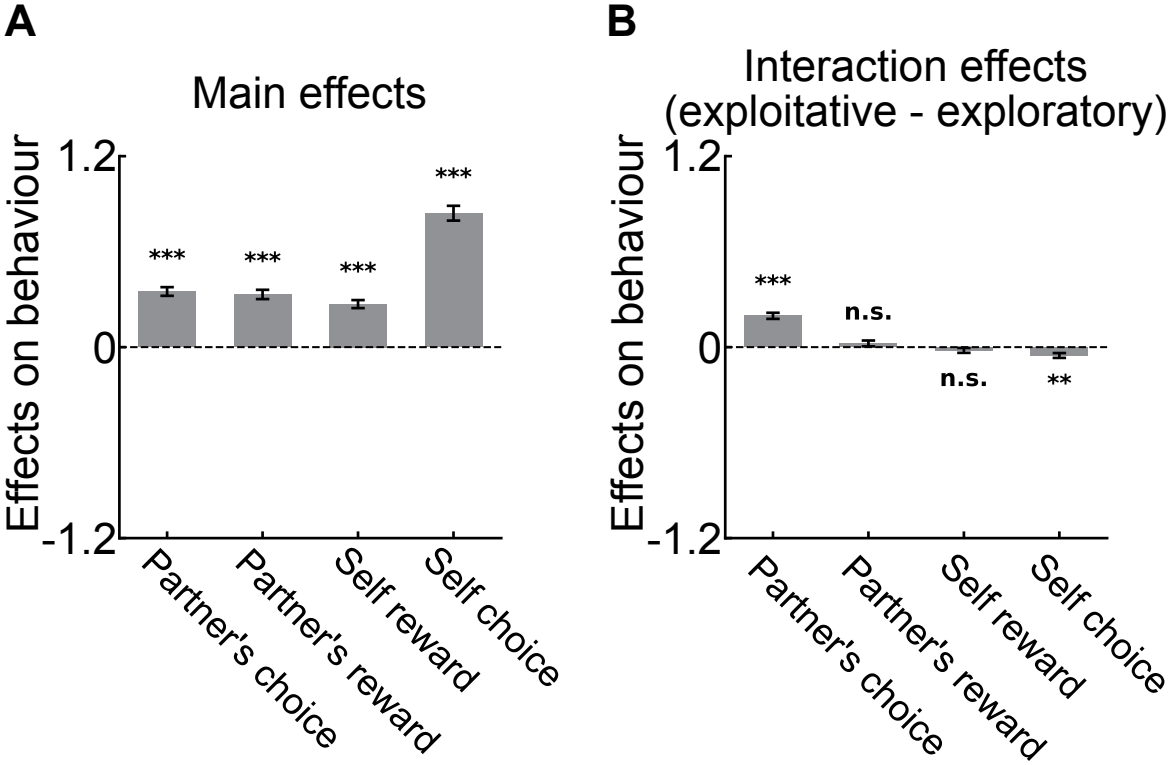
Model-agnostic analysis of participants’ choice behaviour controlling for choice perseveration. **(A)** Main effects. Bars show the effects of partners’ choices, partners’ reward outcomes, participants’ preceding choices (choice perseveration), and participants’ own reward outcomes on participants’ behaviour, estimated from a generalised linear mixed-effects model (GLMM). Error bars indicate ±1 SE. **(B)** Interaction effects. Bars show the interactions between partner condition (exploitative − exploratory) and the predictors in (A), estimated from the same GLMM. Positive (negative) values indicate larger (smaller) effects when paired with exploitative than with exploratory partners. Error bars indicate ±1 SE. In both panels, *p* values are Bonferroni-corrected across the four main effects and four condition interactions (\*\**p <* .01, \*\*\**p <* .001; n.s., not significant).

**Figure S3:**
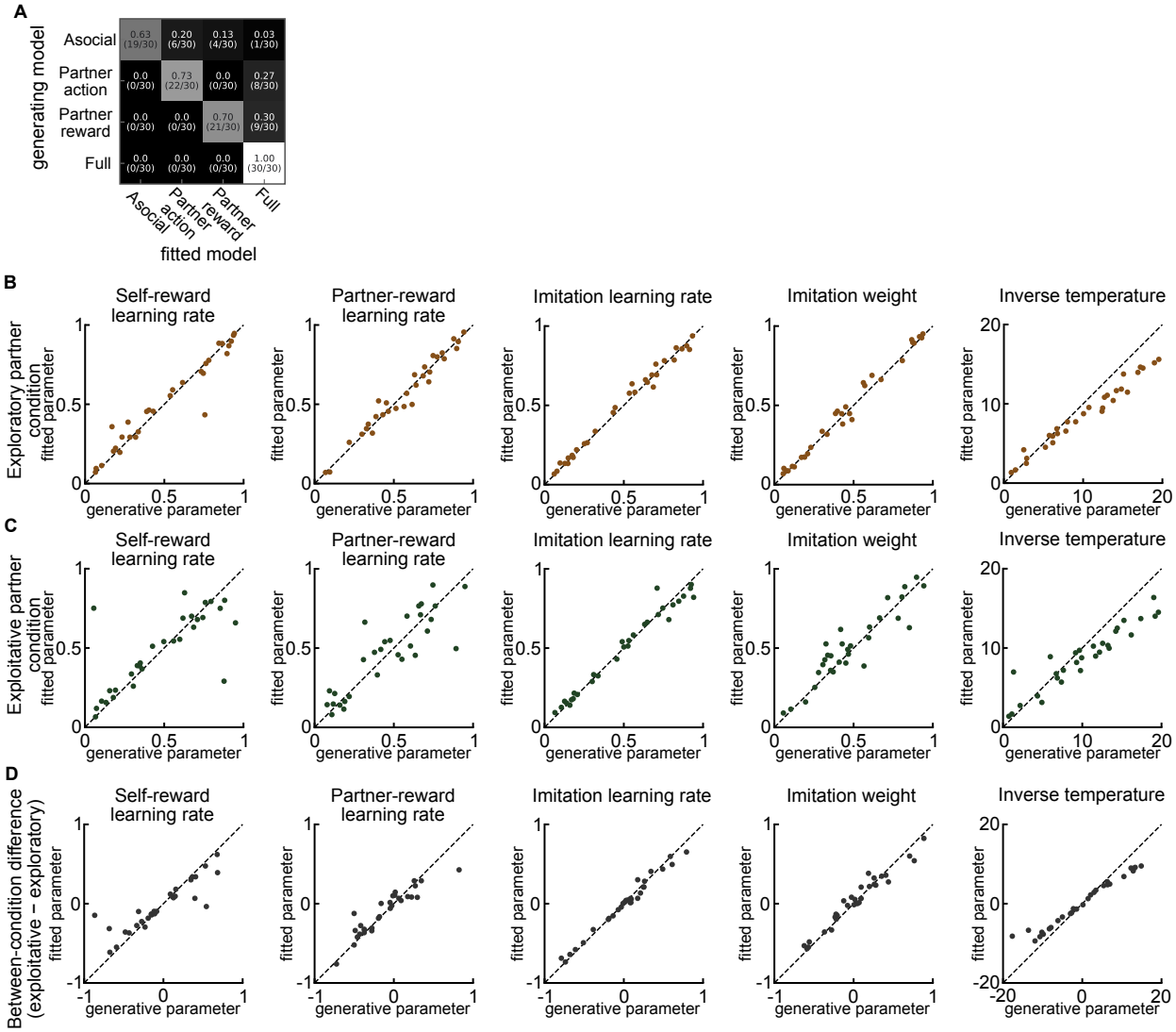
Model and parameter recovery analyses. **(A)** Model recovery. The confusion matrix shows the proportion of simulated datasets generated by each model (rows) for which each candidate model was identified as the best-fit model (columns). Fractions in parentheses indicate the number of simulated datasets best fitted by each candidate model, out of 30 datasets per generating model. Diagonal cells indicate correct model recovery. **(B)** Parameter recovery in the exploratory partner condition. Scatterplots show the relationship between the generative parameter values and the corresponding fitted parameter values for the self-reward learning rate, partner-reward learning rate, imitation learning rate, imitation weight, and inverse temperature. **(C)** Parameter recovery in the exploitative partner condition. Scatterplots show the same relationships as in (B). **(D)** Parameter recovery for between-condition differences. Scatterplots show the relationship between generative and fitted parameter differences (exploitative − exploratory) for the same five parameters shown in (B) and (C). Generative differences are calculated from the parameter values used to simulate each dataset, and fitted differences are calculated from the corresponding posterior means. Both differences are computed on the natural parameter scale. Panels (B)–(D) use the same 30 simulated datasets and model fits. Each point represents a simulated dataset, with corresponding points across panels referring to the same dataset. Dashed lines indicate perfect recovery: fitted value = generative value in (B) and (C), and fitted difference = generative difference in (D).

**Figure S4:**
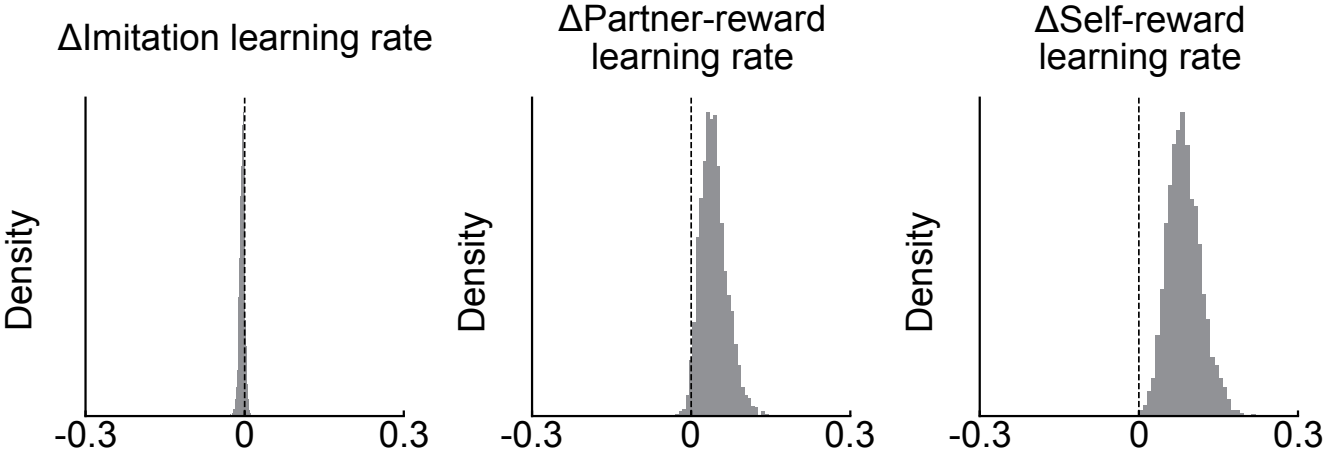
Differences in learning rates between partner conditions in the full model. Histograms show the posterior distributions of the differences in imitation learning rate (left), partner-reward learning rate (middle), and self-reward learning rate (right) between exploitative and exploratory partner conditions (exploitative – exploratory), estimated from the best-fit full model. Positive values indicate higher learning rates when paired with exploitative than with exploratory partners. Dashed vertical lines indicate zero (no difference between conditions).

**Figure S5:**
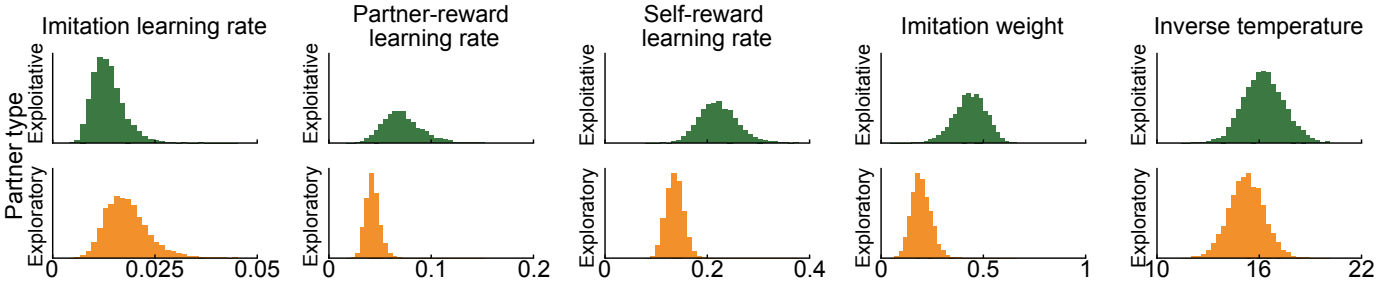
Condition-specific posterior distributions of parameters in the full model. Histograms show the posterior distributions of population parameters estimated from the best-fit full model: imitation learning rate, partner-reward learning rate, self-reward learning rate, imitation weight, and inverse temperature (from left to right). The top row (green) shows the exploitative partner condition, and the bottom row (orange) shows the exploratory partner condition. All parameters are shown on their natural scales, and histogram heights indicate posterior density.

